# Stepwise assembly and diversification of the RNA-directed DNA methylation machinery during green plant evolution

**DOI:** 10.64898/2026.12.22.776294

**Authors:** Runjia Gou, Zhonglian Zhang, Jiang Li

## Abstract

RNA-directed DNA methylation (RdDM) connects small RNAs with chromatin silencing, but the evolutionary assembly of its machinery across green plants remains incompletely resolved. We combined comparative annotation and phylogenetic analysis of ten RdDM-associated protein groups across 217 green plant species and 11 non-plant outgroups with analyses of domain architecture, microsynteny, expression and sequence evolution. Homologs of several chromatin-associated factors and DRM methyltransferases occurred in streptophyte algae, whereas distinct NRPD1 and NRPE1 lineages were recovered in bryophytes and vascular plants. CLSY, SHH and SUVH subfamily diversification was associated with seed plants. RDM1, DMS3, KTF1 and differentiated DRM1/2 were detected only in sampled angiosperms. SAWADEE-like regions were retained in most CLSY1/2 proteins but were not detected in CLSY3/4; structural comparisons predicted altered histone-binding geometry in *Arabidopsis* CLSY1/2. Poaceae contained two NRPE1 lineages differing in GW/WG motif abundance, transcript abundance and coding-sequence constraint. These findings support stepwise elaboration of RdDM-associated machinery through recruitment of older protein families and subsequent duplication and divergence. They provide a framework for testing how polymerase targeting and effector functions evolved, while distinguishing component distributions from evidence of pathway activity.

**Core:** Phylogenomic comparison of ten RdDM-associated protein groups across 217 green plants and 11 outgroups supports stepwise assembly: chromatin-associated homologs and DRM methyltransferases predate land plants, distinct NRPD1/NRPE1 lineages appear in bryophytes and vascular plants, CLSY, SHH and SUVH subfamilies diversify with seed plants, and RDM1, DMS3, KTF1 and DRM1/2 are detected only in angiosperms. These distributions distinguish component emergence from pathway activity and offer a testable framework for the evolution of polymerase targeting and effector functions.

**Gene & Accession Numbers:** Arabidopsis thaliana genes analysed: NRPB1 (AT4G35800), NRPD1 (AT1G63020), NRPE1 (AT2G40030), CLSY1 (AT3G42670), CLSY2 (AT5G20420), SHH1 (AT1G15215), SHH2 (AT3G18380), and DRD1 (AT2G16390), DMS3 (AT3G49250), RDM1 (AT3G22680), DRM1/2/3 (AT5G15380, AT5G14620, AT3G17310), SUVH2/9 (AT2G33290, AT4G13460), KTF1 (AT5G04290). Protein structure: SHH1–H3K9me2 complex, PDB 4IUT. Genome assemblies and proteome sources for all 228 taxa: Additional Table S1.

## Introduction

DNA methylation is a conserved epigenetic modification that contributes to transposable element (TE) silencing, genome stability and the regulation of plant development and environmental responses [1, 2]. In plants, cytosine methylation occurs in CG, CHG and CHH sequence contexts, where H denotes A, T or C [1]. Its genomic distribution reflects the interplay between de novo establishment and subsequent maintenance [3]. RNA-directed DNA methylation (RdDM) provides a small RNA-guided mechanism for establishing DNA methylation and reinforcing transcriptional silencing [4–6]. Beyond TE control, RdDM contributes to developmental, reproductive and stress-associated processes [7–13].

Understanding how its molecular machinery evolved is therefore particularly important for explaining the diversification of plant epigenetic regulation. The canonical RdDM pathway, characterized primarily in angiosperm models, connects small interfering RNA (siRNA) biogenesis with locus-specific DNA methylation [6, 14]. Two specialized RNA polymerases, Pol IV and Pol V, evolved from Pol II and perform distinct functions in this pathway [15–19]. In the first phase, Pol IV is recruited to RdDM target loci, often in heterochromatic regions [20, 21]. This recruitment depends on CLASSY (CLSY) chromatin-remodeling proteins and, at a subset of loci, SAWADEE HOMEODOMAIN HOMOLOG 1 (SHH1), which recognizes histone H3 carrying methylated lysine 9 and unmethylated lysine 4 [20–24]. In *Arabidopsis*, CLSY1/2 and CLSY3/4 mediate distinct targeting mechanisms: CLSY1/2 act with SHH1, whereas CLSY3/4 can participate in sequence-specific recruitment involving REM transcription factors and the adaptor GDE1 [25, 26]. Once targeted, Pol IV transcribes short single-stranded RNAs (ssRNAs), which are converted into double-stranded RNAs (dsRNAs) by RNA-DEPENDENT RNA POLYMERASE 2 (RDR2) [27–29]. The resulting dsRNAs are subsequently cleaved by DICER-LIKE PROTEIN 3 (DCL3) into predominantly 24-nucleotide (nt) siRNAs [29, 30]. In the second phase, the siRNAs associate with ARGONAUTE (AGO) proteins, principally AGO4, AGO6 or AGO9, forming AGO-siRNA complexes [6]. Meanwhile, Pol V is recruited to target loci by the DDR complex comprising DEFECTIVE IN MERISTEM SILENCING 3 (DMS3), DEFECTIVE IN RNA-DIRECTED DNA METHYLATION 1 (DRD1), and RNA-DIRECTED DNA METHYLATION 1 (RDM1) together with the methyl-DNA-binding proteins SU(VAR)3-9 HOMOLOG 2 (SUVH2) and SU(VAR)3-9 HOMOLOG 9 (SUVH9) [31–35]. Pol V transcribes long non-coding scaffold RNAs that serve as platforms for the AGO-siRNA complexes to bind through sequence complementarity [36, 37]. GW/WG-rich regions in the largest Pol V subunit, NRPE1, and in KOW DOMAIN-CONTAINING TRANSCRIPTION FACTOR 1 (KTF1), also known as SPT5-LIKE (SPT5L), facilitate interactions with AGO proteins [38–40]. These interactions help connect sequence recognition to the DNA methyltransferase DOMAINS REARRANGED METHYLASE 2 (DRM2), which establishes methylation in all three cytosine sequence contexts [6, 41].

Although this framework is well established in model angiosperms such as *Arabidopsis thaliana*, the evolutionary histories of its constituent modules remain unevenly resolved across green plant lineages. In particular, the presence of an ancestral protein family does not necessarily imply that it performed its present-day RdDM function, and the absence of an identifiable homolog does not establish the absence of a functional equivalent. A comparative analysis across diverse lineages must therefore distinguish the emergence of recognizable subfamilies from the establishment of an operational pathway.

Here, we investigated ten RdDM-associated protein groups—NRPD1, NRPE1, CLSY, SHH, DRM, DRD1, DMS3, RDM1, SUVH and KTF1—across 217 green plant species and 11 non-plant outgroups. We asked when the principal polymerase, chromatin-targeting and effector components became phylogenetically distinguishable during green plant evolution, how duplication contributed to their diversification, and whether changes in domain architecture accompanied these transitions. We further examined Poaceae NRPE1 paralogs and SAWADEE-like regions in CLSY proteins as examples of lineage-specific and domain-level divergence. Together, these analyses provide a comparative framework for reconstructing the stepwise elaboration of RdDM-associated machinery.

## Results

### Comparative identification of ten RdDM-associated proteins across green plants

Our sampling encompassed 217 green plant species and 11 non-plant outgroups, comprising 228 genomes in total (Additional Table S1). Green plants were represented by one prasinodermophyte, four chlorophytes and 212 streptophytes. The streptophytes included four algal species, eight bryophytes (one hornwort, two liverworts and five mosses) and 200 vascular plants, comprising six lycophytes, nine ferns, eight acrogymnospermae and 177 angiosperms. Angiosperm sampling included four ANA-grade species, 56 monocots, 107 eudicots, eight magnoliids and two Chloranthales species. The outgroups comprised three red algae, one oomycete, one amoebozoan, one fungus and five metazoans.

Across the complete dataset, we retained 892 NRPB1/NRPD1/NRPE1, 1149 CLSY and DRD1/CHR34, 652 SHH, 868 DRM, 263 RDM1, 365 DMS3, 2117 SUVH and 198 KTF1 candidate proteins for phylogenetic analysis (Additional Table S2). These datasets include related proteins used to resolve the evolutionary placement of the ten focal RdDM-associated groups.

### Distinct NRPD1 and NRPE1 lineages were recovered in land plants

The largest subunits of Pol II, Pol IV and Pol V—NRPB1, NRPD1 and NRPE1, respectively—provide markers for investigating polymerase diversification [16, 18]. Screening three candidate orthogroups for protein length and the conserved DFDGD catalytic motif yielded 892 sequences, including nine non-plant proteins, for maximum-likelihood analysis (Fig. 1; Additional Table S2; Additional Data S1). Three principal green plant clades contained the characterized *A. thaliana* proteins NRPB1 (AT4G35800), NRPD1 (AT1G63020) and NRPE1 (AT2G40030), with 360, 244 and 278 sequences, respectively (Fig. 1b). NRPB1 sequences contained characteristic C-terminal heptad repeats [42]. NRPD1 and NRPE1 were generally associated with DUF3223, whereas repeated C-terminal GW/WG motifs distinguished NRPE1 from NRPD1 [38]. However, DUF3223 could not be detected in several NRPD1 and NRPE1 sequences, likely due to C-terminal truncations introduced during genome annotation, although sequence divergence cannot be excluded. NRPB1 was recovered throughout the sampled green plant lineages. By contrast, NRPD1/NRPE1-related proteins were not detected in the sampled prasinodermophyte or chlorophytes. A single *Chara braunii* sequence was placed outside the differentiated NRPD1 and NRPE1 groups and is referred to here as an unresolved NRPD1/NRPE1-related homolog. No corresponding candidate was recovered from the other three sampled streptophyte algae. NRPD1 and NRPE1 lineages were present in bryophytes and vascular plants, placing their differentiation at or before the diversification of the sampled land plants, which is consistent with the previous study [19]. The *Chara braunii* sequence may help illuminate an earlier stage of polymerase evolution, but its presence alone does not establish an ancestral Pol IV/V function.

**Fig. 1.**
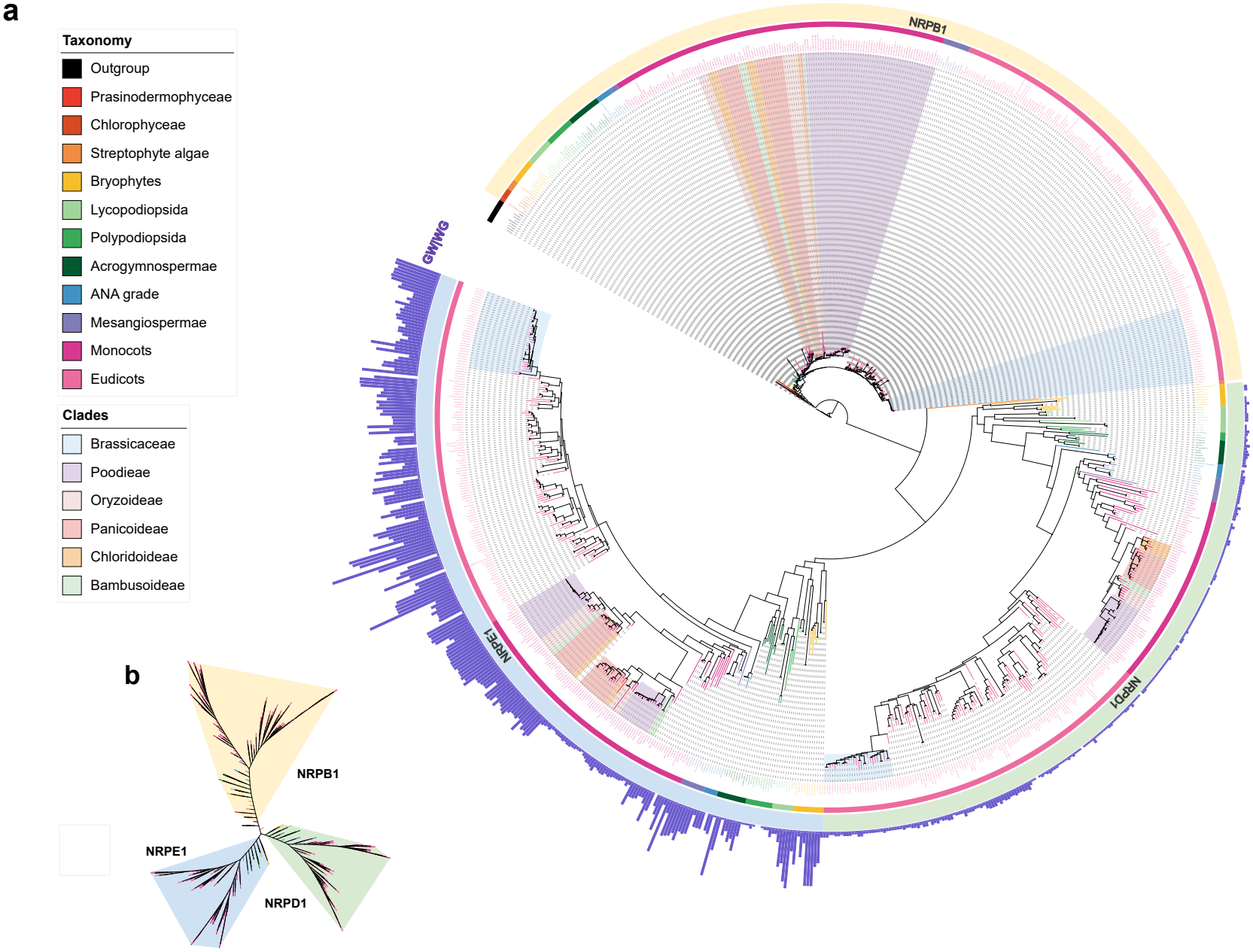
. Maximum-likelihood phylogeny of NRPB1, NRPD1, and NRPE1 proteins identified in the analyzed genomes. (a) Rooted maximum-likelihood tree of NRPB1/D1/E1 proteins. Purple radial bars flanking the NRPD1 and NRPE1 clades denote the number of C-terminal GW/WG motifs. (b) Unrooted visualization of the major clades derived from the full phylogeny in (a).

### Poaceae NRPE1 paralogs differ in C-terminal architecture, expression and sequence constraint

Poaceae NRPE1 proteins formed two monophyletic groups that differed markedly in C-terminal GW/WG motif abundance (Fig. 1a; Additional Table S3). The high-GW/WG group contained a mean of 21.46 motifs per protein, compared with 4.18 in the low-GW/WG group. Low-GW/WG proteins also had shorter full-length sequences and C-terminal regions (Fig. 2a). Although NRPE1 motif counts varied within and among other land plant lineages, a comparable phylogenetically partitioned contrast was not recovered outside Poaceae in our sampling.

**Fig. 2.**
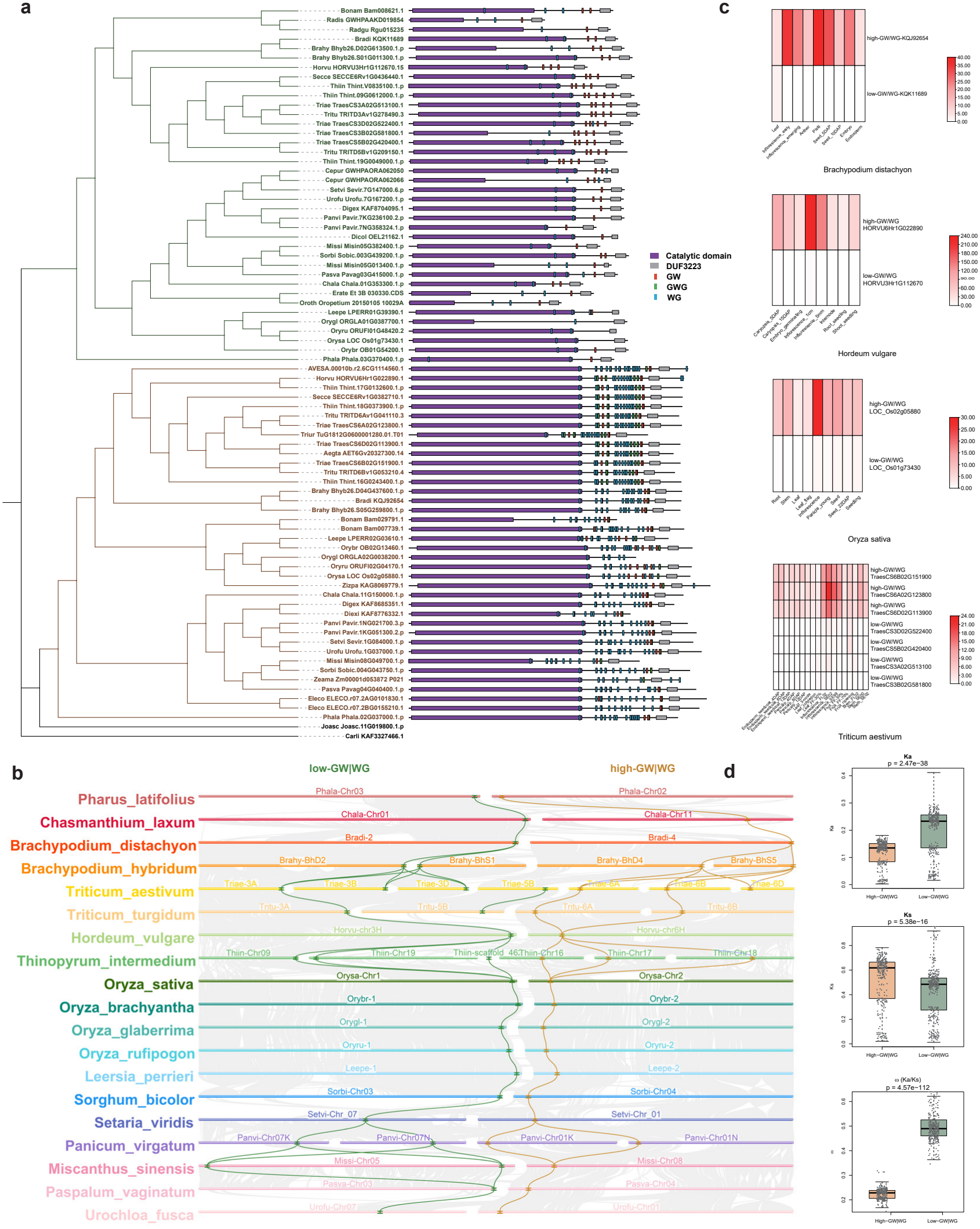
Divergence of the two Poaceae NRPE1 subtypes. (a) Schematic comparison of protein length and C-terminal GW/WG motif content between high- and low-GW/WG subtypes. GWG motifs are shown as single green blocks, and their constituent GW and WG blocks are not separately displayed, exact counts should be based on Additional Table S3. (b) Local microsynteny of genomic regions harboring high-GW/WG and low-GW/WG *NRPE1* genes in representative Poaceae species. (c) Expression levels of the two *NRPE1* subtypes across tissues of four Poaceae species (*Brachypodium distachyon*, *Hordeum vulgare*, *Oryza sativa* and *Triticum aestivum*). (d) Distributions of pairwise Ka, Ks, and ω(Ka/Ks) values for sequence pairs within the high-GW/WG and low-GW/WG groups. *P* values from Wilcoxon rank-sum tests are shown.

Microsynteny analysis across 19 Poaceae species identified conserved genomic neighborhoods for each subtype, including in the early-diverging Poaceae species *Pharus latifolius* and representatives of the BOP and PACMAD clades (Fig. 2b). However, detectable microsynteny was not recovered between the genomic neighborhoods of the two subtypes. Together with the phylogeny, their distribution is consistent with a duplication predating diversification of the sampled Poaceae. Additional evidence is required to determine whether this duplication is attributable to the Poaceae-specific ρ whole-genome duplication.

Expression profiles from *B. distachyon*, *H. vulgare*, *O. sativa* and *T. aestivum* showed consistently lower transcript abundance for low-GW/WG *NRPE1* copies across the surveyed tissues, with some profiles approaching the detection limit (Fig. 2c; Additional Table S3). This pattern demonstrates expression divergence between the high- and low-GW/WG groups, but does not exclude expression in unexamined cell types, developmental stages or environmental conditions.

Pairwise coding-sequence comparisons also differed between the two groups (Fig. 2d). Median Ka was 0.2331 in the low-GW/WG group and 0.1348 in the high-GW/WG group, whereas median Ks was 0.4847 and 0.6181, respectively. Median ω was correspondingly higher in the low-GW/WG group, at 0.4896 compared with 0.2285 in the high-GW/WG group. Both medians remained below 1. These descriptive patterns are compatible with weaker purifying constraint in the low-GW/WG group, although pairwise estimates share sequences and cannot be treated as independent evolutionary replicates.

### CLSY and DRD1/CHR34 diversified before the seed plant radiation

CLSY and DRD1 belong to the SNF2 ATPase superfamily and participate in the chromatin association of Pol IV and Pol V, respectively. Screening for length and the SNF2_N and Helicase_C domains yielded 1149 sequences (Fig. 3; Additional Table S2; Additional Data S2).

**Fig. 3.**
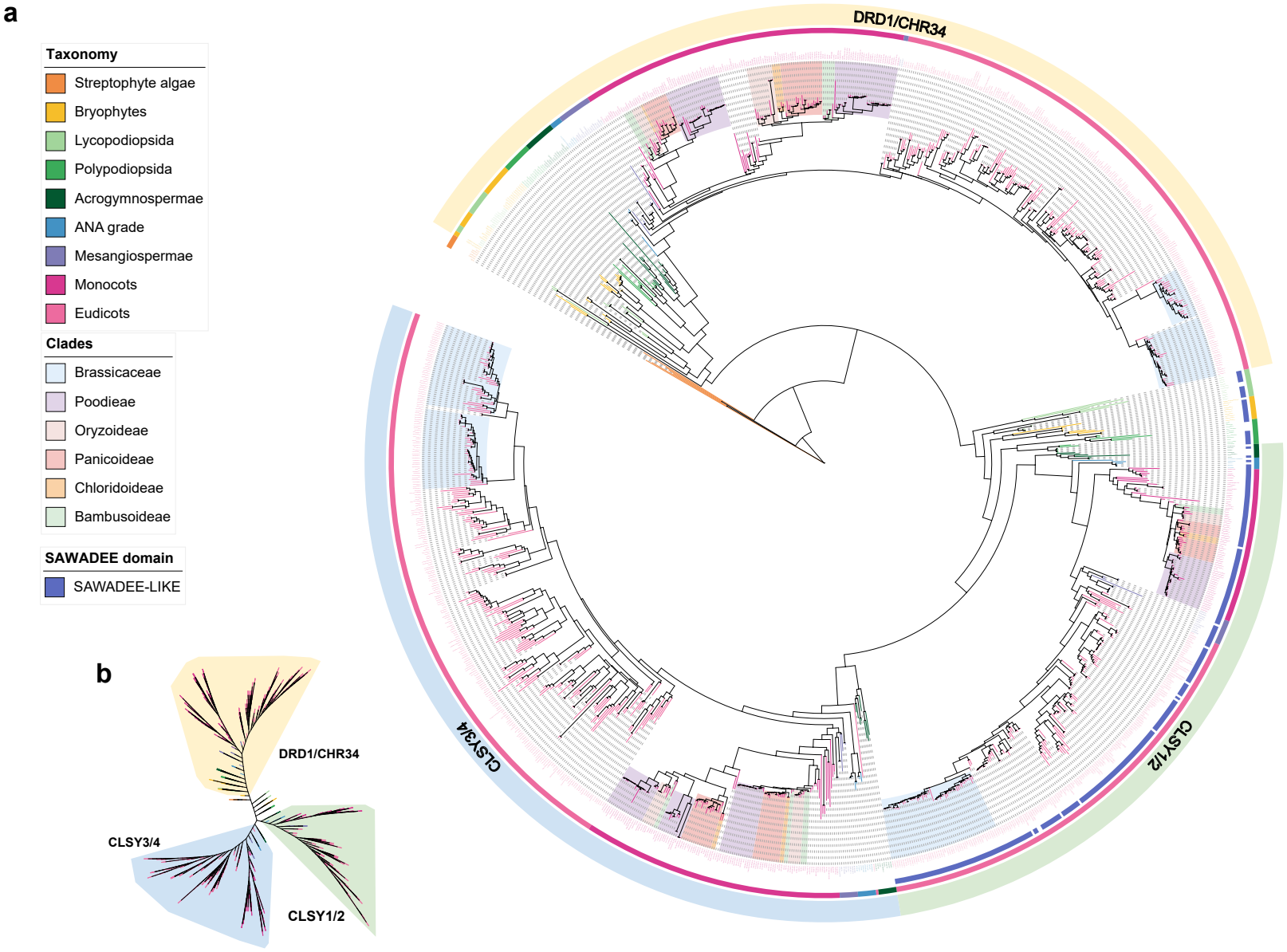
Maximum-likelihood phylogeny of DRD1 and CLSY proteins annotated in the analyzed genomes. (a) Rooted maximum-likelihood tree of DRD1/CHR34 and CLSY proteins. Purple blocks beside sequence names indicate the presence of a SAWADEE domain detected by the CLSY-specific HMM. (b) Unrooted visualization of the major clades derived from the full phylogeny in (a).

The phylogeny recovered a DRD1/CHR34 clade containing 446 proteins, a CLSY1/2 clade containing 271 proteins and a CLSY3/4 clade containing 393 proteins (Fig. 3b). These clades included the corresponding characterized *A. thaliana* proteins. Six additional sequences, comprising two copies from each of three streptophyte algal species, were associated with the early diversification of the broader CLSY–DRD1/CHR34 group (Fig. 3b). Their placement indicates that related SNF2 ATPases predate land plants, although their precise relationships to the differentiated land plant subfamilies require cautious interpretation.

The DRD1/CHR34 lineage was recovered in bryophytes and vascular plants. A further 33 CLSY-related sequences from bryophytes, lycophytes and ferns fell outside the differentiated CLSY1/2 and CLSY3/4 groups. Both differentiated CLSY groups were recovered in acrogymnospermae and angiosperms, consistent with a duplication at or before the common ancestor of sampled seed plants. Hereafter, these 33 earlier-diverging sequences are referred to as early-diverging CLSY homologs.

### SHH subfamily diversification and contrasting angiosperm copy-number profiles

In *Arabidopsis*, SHH1 binds histone tails marked by H3K9 methylation and unmethylated H3K4, and is required for Pol IV targeting by CLSY1 and CLSY2 [23, 24]. Previous studies in maize also showed that SHH2 associates with both Pol IV and Pol V, and may also contribute to targeting both polymerases to RdDM sites [43, 44]. We retained 652 proteins containing both SAWADEE domain and homeodomain for phylogenetic analysis (Fig. 4; Additional Table S2; Additional Data S3). Two principal clades contained *A. thaliana* SHH1 (AT1G15215) and SHH2 (AT3G18380), with 303 and 299 sequences, respectively.

**Fig. 4.**
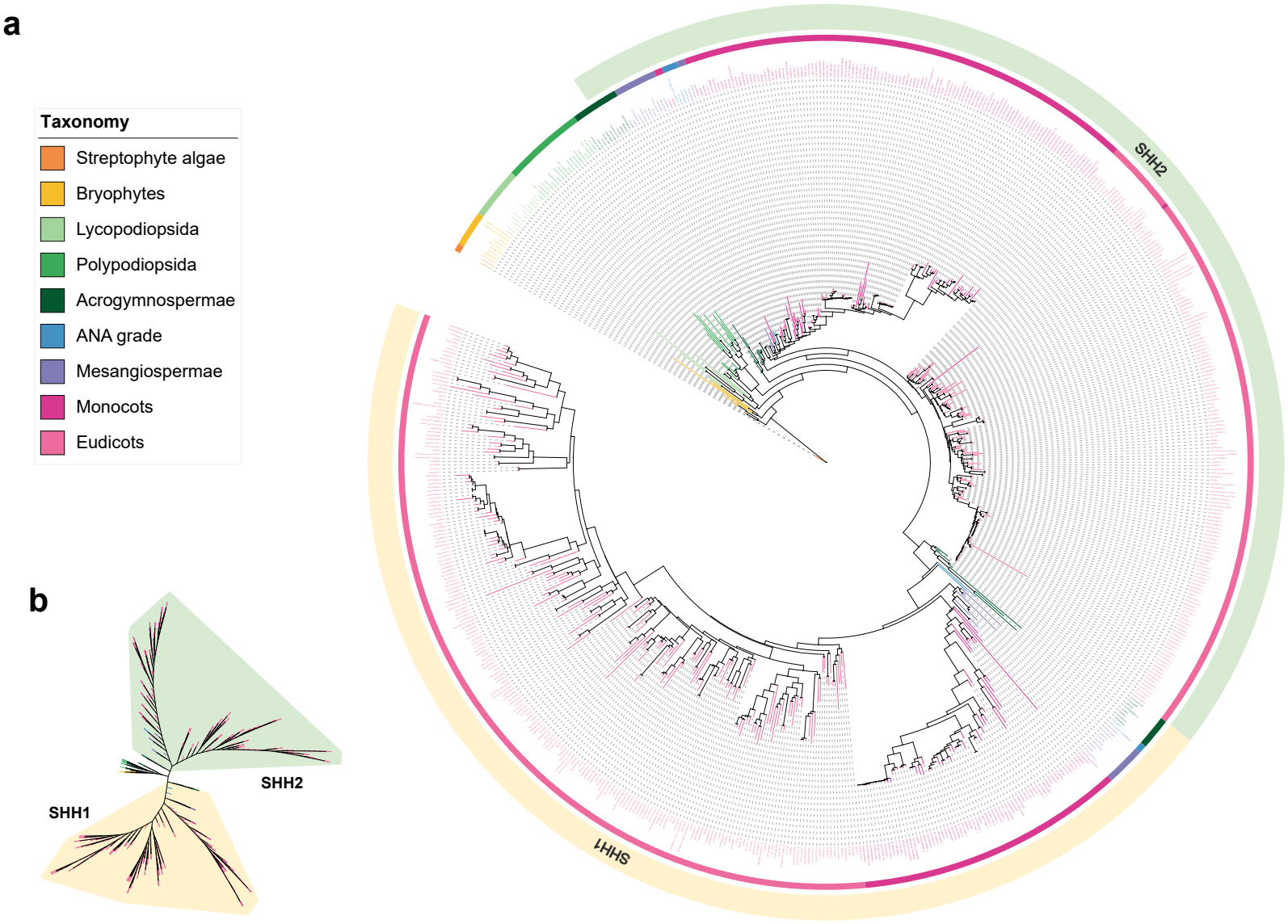
Maximum-likelihood phylogeny of SHH proteins annotated in the analyzed genomes. (a) Rooted maximum-likelihood tree of SHH proteins. (b) Unrooted visualization of the major clades derived from the full phylogeny in (a).

The remaining 50 sequences included homologs from streptophyte algae and non-seed land plants, together with five acrogymnospermae sequences outside the differentiated SHH1 and SHH2 clades. Thus, distinct SHH1 and SHH2 groups were recovered in seed plants, while some acrogymnospermae retained additional SHH-related lineages.

SHH1 and SHH2 exhibited contrasting mean copy-number profiles in monocots and eudicots (Additional Table S2). SHH1 averaged 1.42 copies per species in monocots and 2.05 in eudicots, whereas SHH2 averaged 2.33 copies per species in monocots and 1.59 in eudicots. These descriptive differences suggest lineage-specific duplication or retention patterns, potentially contributing to differences in RdDM targeting between these major angiosperm groups. This possibility is supported by functional divergence between SHH1 and SHH2: the maize SHH2 SAWADEE domain preferentially binds H3K9me1 rather than H3K9me2/3, whereas *Arabidopsis* SHH1 binds all three H3K9 methylation states with similar affinity [44]. Structural comparison shows that the ZmSHH2 aromatic cage is slightly smaller than that of SHH1, and a Glu residue that strengthens H3K9me1 binding in SHH2 is replaced by a less polar His in SHH1 [44]. This functional divergence is consistent with the phylogenetic separation of SHH1 and SHH2 in seed plants. However, ploidy, genome duplication history and phylogenetic sampling should be taken into account before linking copy-number differences to functional divergence.

### CLSY subfamilies differ in SAWADEE-like domain retention and predicted binding-site geometry

CD-Search detected SAWADEE superfamily matches in 49 of the 304 early-diverging CLSY and CLSY1/2 proteins, but none in CLSY3/4 (Additional Table S4). A CLSY-specific HMM constructed from these 49 regions recovered SAWADEE-like segments in 260 of 271 CLSY1/2 proteins (95.94%) and 26 of 33 early-diverging CLSY homologs (78.79%), compared with none of the 393 CLSY3/4 proteins (Fig. 3a; Additional Table S4). These results support widespread retention of a divergent SAWADEE-like region in CLSY1/2 and its absence or substantially greater divergence in CLSY3/4.

Alignment of representative CLSY and SHH regions revealed substitutions at positions corresponding to residues implicated in SHH1 recognition of H3K9me2 and unmethylated H3K4 (Additional Fig. S1). The characterized SHH1 residues include F162 and F165, which contribute to H3K9me2 recognition, and D141 and Y212, which contribute to recognition of unmethylated H3K4 [24]. Conservation at these positions varied among CLSY homologs, suggesting that retention of a SAWADEE-like fold need not imply retention of SHH1-like binding properties.

Superposition of the predicted *A. thaliana* CLSY1 and CLSY2 SAWADEE-like regions onto the SHH1–H3K9me2 structure yielded Cα RMSDs of 1.47 Å and 3.14 Å, respectively (Fig. 5a). The models retained a broadly similar fold, but differed locally around the position occupied by the histone peptide in the SHH1 complex (Fig. 5b,c). In particular, a lysine side chain at the position corresponding to SHH1 Pro185 and the CLSY1/2 Pro92-Glu93-Pro94 motif (corresponding to SHH1 Ala210 and Leu211) projected towards the reference peptide-binding space. These features predict altered compatibility with the SHH1-bound peptide conformation, suggesting a possible impact on H3K9me2 binding.

**Fig. 5.**
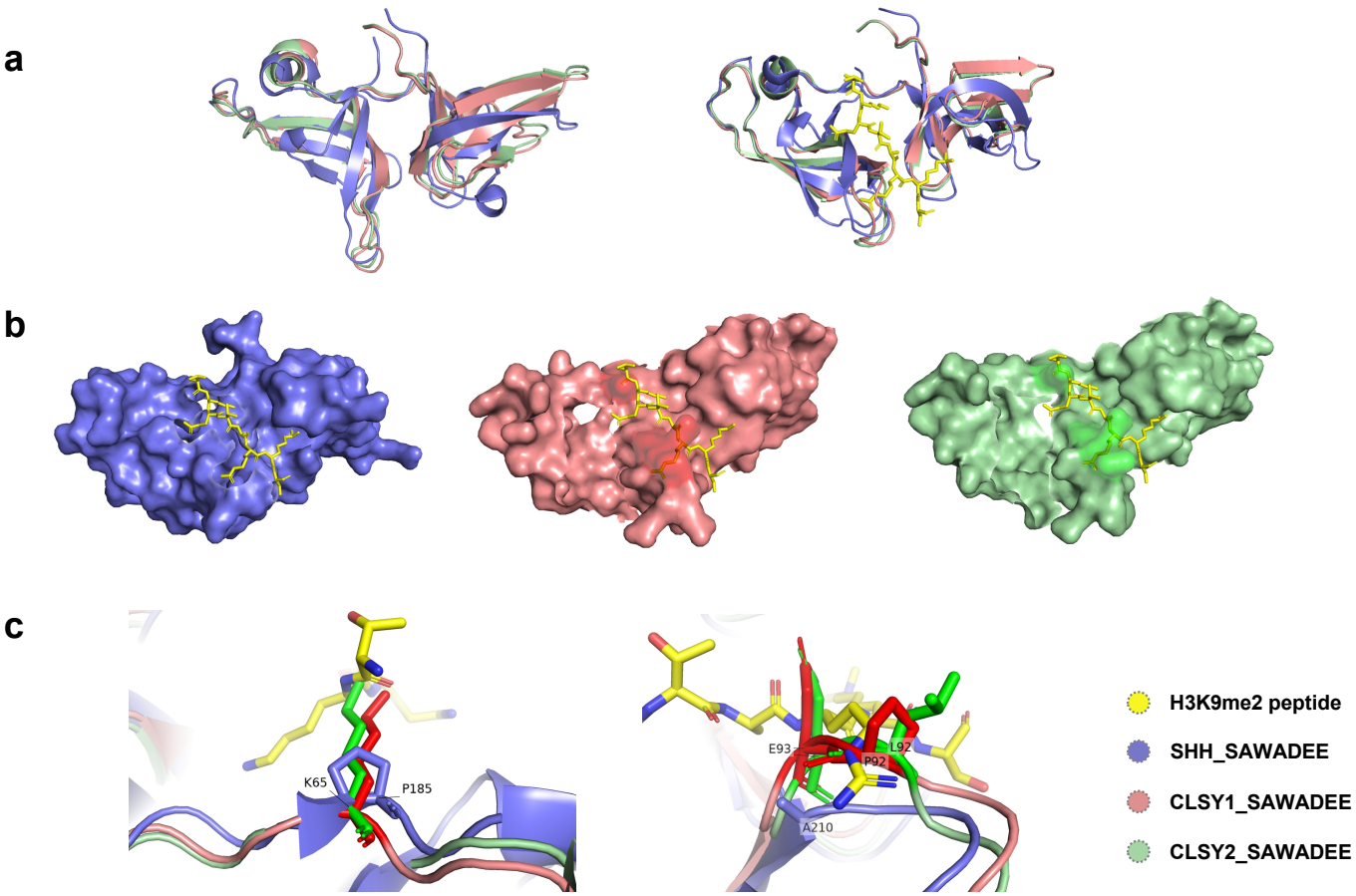
Structural comparison of CLSY1 and CLSY2 SAWADEE domains. (a) Superposition of the AlphaFold-predicted SAWADEE domains of *Arabidopsis* CLSY1 and CLSY2 onto the SHH1 SAWADEE–H3K9me2 complex (PDB: 4IUT). (b) Surface representation of the SAWADEE domains, highlighting the H3K9me2-binding pocket in SHH1, CLSY1, and CLSY2. (c) Detailed view of the binding pockets in CLSY1 and CLSY2, showing residues that contribute to steric occlusion (sticks).

A branch-site analysis of the SAWADEE-region alignment yielded a likelihood-ratio statistic of 3.33 and *P* = 0.068 under the χ² calibration used here. This result did not meet the 0.05 significance threshold and therefore provides no evidence for episodic positive selection.

Taken together, the domain and structural analyses indicate divergence of SAWADEE-like regions among CLSY subfamilies and motivate direct tests of their binding properties and evolutionary constraints.

### RDM1 and DMS3 candidates were recovered only in sampled angiosperms

In addition to DRD1, the characterized *Arabidopsis* DDR complex contains RDM1 and DMS3. Domain-based screening yielded 263 RDM1 and 365 DMS3 candidate proteins for phylogenetic analysis (Additional Figs. S2 and S3; Additional Table S2; Additional Data S4 and S5). Both groups were recovered only in angiosperms under the identification criteria used here. Their distributions therefore distinguish the sampled angiosperms from the non-angiosperm lineages, in which DRD1-related proteins were already present. However, these non-detections do not exclude highly divergent homologs, missing gene models or alternative Pol V-associated factors outside angiosperms.

### SUVH2/9 differentiation was associated with seed plants

SUVH2 and SUVH9 recognize methylated DNA through their SRA domains and promote Pol V recruitment through interactions involving the DDR complex [45–47]. They should be distinguished from SUVH family members that catalyze H3K9 methylation [48]. Moreover, SUVH2 and SUVH9 are differentially expressed during plant development and contribute at least partially non-redundantly to RdDM, with SUVH2 playing a major role at the seedling stage and SUVH9 during vegetative growth [49].

Screening for SET, SRA and Pre-SET domains yielded 2117 SUVH proteins (Additional Fig. S4a; Additional Table S2; Additional Data S6). The phylogeny recovered four principal groups corresponding to SUVH4, SUVH5/6, SUVH2/9 and SUVH1/3/7/8, consistent with previous analyses [50]. In the rooted topology, SUVH4 was sister to the remaining groups, followed by SUVH5/6, with SUVH2/9 and SUVH1/3/7/8 forming the remaining major branch (Additional Fig. S4b).

The subtree containing SUVH2/9, SUVH1/3/7/8 and associated early-diverging homologs comprised 1212 sequences (Additional Fig. S4c; Additional Data S7). Homologs from streptophyte algae, bryophytes, lycophytes and ferns fell outside the differentiated seed plant groups. Similar to the findings in SHH, seven additional acrogymnospermae sequences also occurred outside these named subfamilies. Based on these observations, SUVH diversification broadly paralleled the seed plant-associated differentiation of CLSY and SHH, while retaining a more complex history than a simple replacement of an ancestral lineage.

### KTF1 candidates were recovered only in sampled angiosperms

KTF1/SPT5L contributes to the coupling of Pol V transcription with downstream RdDM machinery [39, 51, 52]. Candidate sequences containing NGN and KOW domains yielded a phylogeny of 198 proteins (Additional Fig. S5; Additional Table S2; Additional Data S8). As for RDM1 and DMS3, KTF1 candidates were recovered only in sampled angiosperms. This distribution is consistent with lineage-associated elaboration of the Pol V effector machinery.

### DRM subfamily differentiation was recovered in angiosperms

DRM2 is the principal catalytic effector of canonical RdDM in *Arabidopsis* and can establish methylation in CG, CHG and CHH contexts [2, 53]. In addition to DRM2, the *Arabidopsis thaliana* DRM family includes DRM1 and DRM3. *DRM1* is expressed predominantly in egg cells, whereas DRM3 is a catalytically inactive paralog [54, 55].

Phylogenetic analysis of 868 DRM-related proteins recovered a DRM1/2 clade containing 537 sequences and a DRM3 clade containing 238 sequences (Fig. 6; Additional Table S2; Additional Data S9). The remaining 93 sequences were homologs from streptophyte algae and non-angiosperm land plants. Distinct DRM1/2 and DRM3 groups were recovered only in angiosperms, consistent with subfamily differentiation at or before the diversification of sampled flowering plants.

**Fig. 6.**
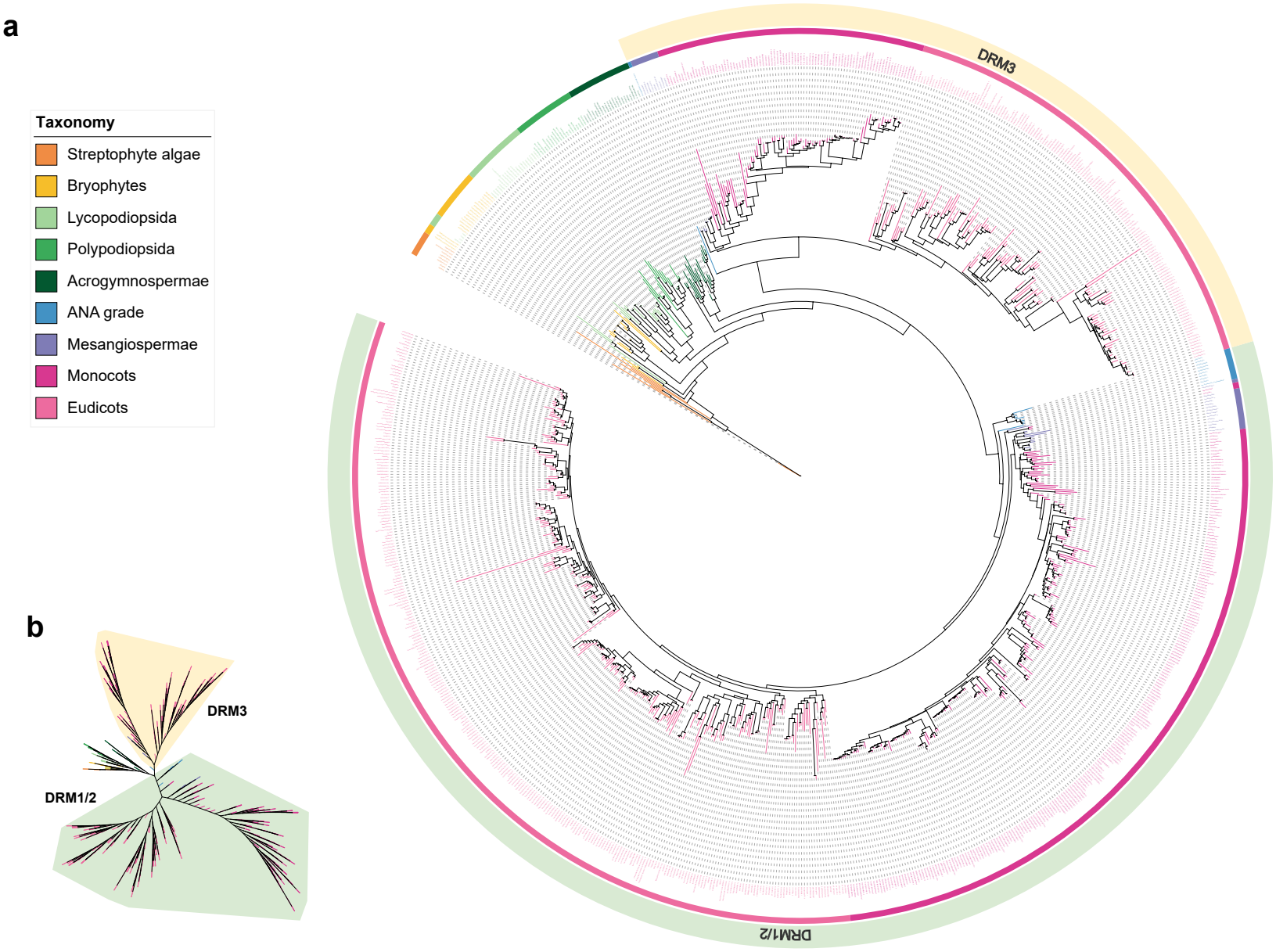
Maximum-likelihood phylogeny of DRM proteins annotated in the analyzed genomes. (a) Rooted maximum-likelihood tree of DRM proteins. (b) Unrooted visualization of the major clades derived from the full phylogeny in (a).

This distribution separates the older occurrence of DRM-related proteins from the later recovery of recognizable angiosperm subfamilies. It does not imply that earlier-diverging DRM proteins lacked methyltransferase activity or participation in RNA-guided silencing. Indeed, functional work in the moss *Physcomitrium patens*—formerly *Physcomitrella patens*—has demonstrated a contribution of DRM-associated processes to methylation, although their effect on global methylation differs from that observed in *Arabidopsis* [56].

### RdDM-associated component repertoires expanded across successive plant divergences

The combined occurrence patterns reveal successive changes in the RdDM-associated protein repertoire (Fig. 7; Additional Table S2). None of the ten focal groups was recovered from the sampled prasinodermophyte or chlorophytes under our criteria; this statement excludes NRPB1 and other broadly conserved relatives included for phylogenetic context.

**Fig. 7.**
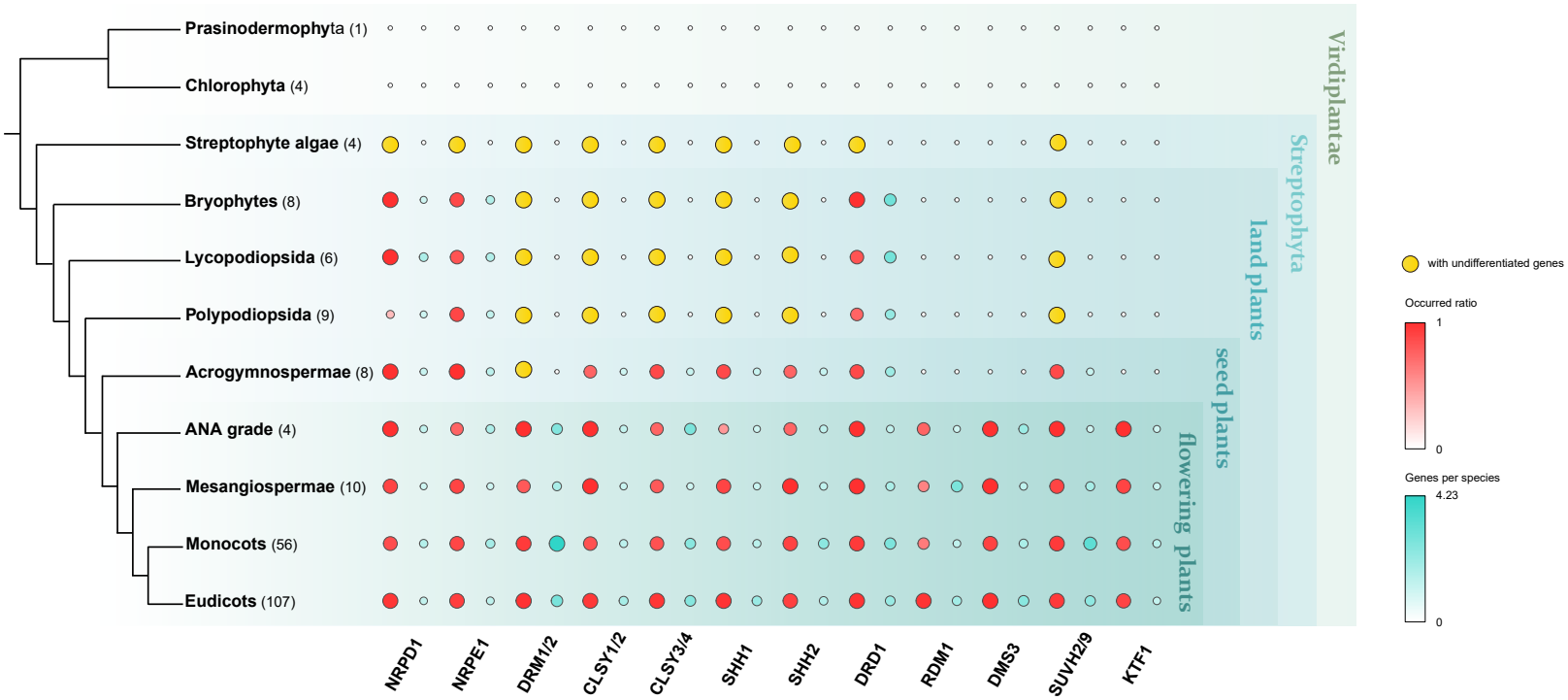
Distribution of RdDM-associated protein families across major Viridiplantae lineages. Red color gradient indicates occurrence ratio (proportion of species with detected homologs), and teal color gradient indicates average gene copy number per species among species with detected homologs. Yellow circles denote lineages in which only undifferentiated ancestral forms were identified. Open circles indicate no homolog detected.

Streptophyte algae contained homologs associated with several chromatin-related groups and DRM, together with the unresolved *C. braunii* NRPD1/NRPE1-related sequence. Distinct NRPD1 and NRPE1 groups were recovered in bryophytes and vascular plants. CLSY, SHH and SUVH subfamily differentiation was associated with seed plants, whereas RDM1, DMS3, KTF1 and differentiated DRM1/2 were recovered only in sampled angiosperms.

The angiosperm lineage therefore contained representatives of all ten investigated groups. This pattern supports stepwise elaboration of the component repertoire, but does not establish that canonical RdDM is restricted to angiosperms or that every sampled angiosperm possesses an identical functional pathway.

## Discussion

### Stepwise elaboration of an RNA-guided chromatin-silencing system

Overall, our comparative analysis of ten RdDM-associated protein groups across 217 green plant species supports an evolutionary history in which the RdDM-associated machinery was assembled through recruitment of older protein families, followed by duplication and divergence of polymerase, targeting and effector components at different evolutionary stages. Several chromatin-associated homologs predate land plants, distinct NRPD1 and NRPE1 lineages were recovered in bryophytes and vascular plants, and additional subfamily differentiation accompanied seed plant and angiosperm diversification (Fig. 7). Rather than identifying a single point at which RdDM originated, these results collectively define successive changes in the molecular repertoire from which contemporary RdDM pathways were built.

An important distinction is that gene-family history and pathway function need not coincide [57]. A protein may have acquired an RdDM-associated role after its family originated, and different lineages may implement related biochemical functions using non-identical protein complexes. Consequently, our findings support a model of stepwise molecular elaboration.

### Older chromatin-associated proteins provided potential substrates for recruitment

The occurrence of CLSY/DRD1-related ATPases (Fig. 3), SHH-related proteins (Fig. 4), SUVH proteins (Additional Fig. S4) and DRM homologs (Fig. 6) in streptophyte algae indicates that several key components of the later RdDM-associated repertoire had deeper evolutionary origins. Their ancestral functions remain unresolved. They may have participated in broader chromatin regulation before their eventual recruitment into the specialized polymerase-centered machinery characterized in land plants.

NRPD1 and NRPE1 lineages in bryophytes and vascular plants (Fig. 1) are consistent with an early differentiation of the Pol IV–Pol V framework [19]. The unresolved *C. braunii* homolog raises the possibility of an earlier stage in this history, but denser algal sampling and targeted validation are needed to establish its placement and function. Similarly, the diversification of CLSY- and DRD1-related ATPases (Fig. 3) is compatible with increasing differentiation of polymerase-targeting mechanisms, although phylogenetic co-occurrence alone does not demonstrate coevolution or shared timing of functional recruitment [58].

Functional studies in early-diverging land plants clearly underline the need to separate component presence from the scale of pathway activity [59]. In the bryophytes *P. patens*, DRM- and RDR2-associated processes have relatively limited effects on global methylation, while other methyltransferases make major contributions [56]. DCL3-dependent small RNAs are also present in *P. patens*, although their size distribution differs from the prominent 24-nt populations observed in many angiosperms [60]. These observations demonstrate that related components can operate within different methylation landscapes; they do not, by themselves, establish the ancestral function of RdDM throughout early land plants.

### Seed plant diversification expanded potential targeting mechanisms

The recovery of differentiated CLSY1/2 and CLSY3/4 (Fig. 3), SHH1 and SHH2 (Fig. 4), and SUVH2/9-associated groups (Additional Fig. S4) in seed plants suggests an expansion of the molecular repertoire available for chromatin targeting. Previous phylogenetic studies have also reported seed plant-associated differentiation of RDR2 and the Pol V subunit NRPE5 [19, 61]. Together, these histories are compatible with progressive specialization of both small RNA production and polymerase recruitment. However, the apparent absence of a separately resolved RDR2 subfamily in an earlier lineage would not exclude the relevant biochemical activity in a less differentiated RDR homolog [61].

The SHH1 SAWADEE domain adopts a tandem Tudor-like fold and functions as a dual lysine reader that probes both unmethylated H3K4 and methylated H3K9 [24]. Key residues within both lysine-binding pockets are required in vivo for siRNA and DNA methylation levels and for Pol IV occupancy at RdDM targets [24]. The distribution of SAWADEE-like regions in CLSY family provides a candidate example of domain-level specialization. Such regions were detectable in most CLSY1/2 proteins but not in CLSY3/4 (Fig. 3; Additional Table S4), and the *Arabidopsis* CLSY1/2 structural models differed from SHH1 around the reference histone-binding site (Fig. 5; Additional Fig. S1). Consistent with this, Pol IV targeting by CLSY1 and CLSY2 requires the SAWADEE-domain protein SHH1 [23, 24], whereas CLSY3/4 act independently of SHH1 [25]. One possibility is that histone recognition became increasingly partitioned between CLSY-associated factors and SHH proteins. Under this model, altered dependence on direct histone binding could have changed selection on the CLSY SAWADEE domain.

This explanation remains a hypothesis. The current structural comparisons do not establish ancestral histone-binding activity, loss of that activity in CLSY1/2, or functional compensation by SHH1. Likewise, the branch-site test does not directly test relaxation of selection. Histone-binding assays, mutational analysis of the predicted binding pocket and explicit tests of selection relaxation would help distinguish these possibilities. The REM–GDE1-associated recruitment mechanism characterized for *Arabidopsis* CLSY3/4 provides a useful mechanistic comparison [26], but its broader distribution across seed plants remains to be established.

### Angiosperms harbor a more extensively differentiated recoverable repertoire

The angiosperm-only recovery of RDM1 (Additional Fig. S2), DMS3 (Additional Fig. S3) and KTF1 (Additional Fig. S5) under our criteria, together with differentiated DRM1/2 and DRM3 groups (Fig. 6), marks a further notable change in the surveyed repertoire. Published analyses of other RdDM-associated proteins, including NRPD4/E4 and AGO subfamilies, also indicate additional differentiation in angiosperms [19, 61]. These patterns are consistent with continued elaboration of polymerase-associated and downstream effector modules.

Functional studies in *Arabidopsis* show that RDM1, DMS3 and DRD1 form the DDR complex required for Pol V-dependent transcript accumulation and genome-wide Pol V chromatin association [33–35]. Nevertheless, non-angiosperm Pol V should not be assumed to operate through a simplified version of the *Arabidopsis* complex. Divergent homologs, lineage-specific partners or alternative molecular arrangements remain possible. Moreover, the DDR complex assembles stepwise, with the DR complex (DMS3-RDM1) forming first and DRD1 binding subsequently enabling Pol V recruitment [62]. These findings suggest that the angiosperm-associated elaboration of RDM1 and DMS3 may represent an additional layer of regulation, rather than an essential prerequisite for Pol V function. Establishing the composition of Pol V-associated complexes in bryophytes, ferns and gymnosperms would directly test whether the observed distributions reflect genuine additions to the machinery or limits of sequence-based detection.

Variation in small RNA profiles also cautions against a linear progression from weak to strong RdDM. For example, 24-nt siRNAs in acrogymnospermae can be enriched in reproductive tissues [63–65]. The contribution of RdDM is therefore likely to depend on tissue, developmental stage, TE composition and the activities of other methylation pathways. Contrasts between *Arabidopsis* and a moss cannot be readily extrapolated to all angiosperms and non-angiosperms without broader functional sampling.

### Poaceae NRPE1 duplication illustrates lineage-specific divergence

The two Poaceae NRPE1 groups provide a more recent example of diversification within an established RdDM-associated component. Their contrasting GW/WG motif abundance, C-terminal length, transcript abundance and pairwise ω distributions indicate divergence at several molecular levels (Fig. 2). Because GW/WG-rich regions, also known as Ago-binding platform and Ago-hook, mediate interactions with AGO proteins [38, 40], the C-terminal differences identify a plausible basis for altered molecular interactions. This interpretation is reinforced by the observation that the NRPE1 Ago-binding platform is intrinsically disordered and evolves under relaxed negative selection, with frequent tandem-repeat expansion and contraction producing substantial variation in Ago-hook number while preserving repetitive character [66]. GW/WG motifs form functionally conserved AGO-binding platforms, and although a single GW motif is sufficient for AGO4 binding, multiple motifs increase AGO4 recovery [38]. NRPE1 CTDs are also known to diverge rapidly through illegitimate recombination, and AGO-hook peptide frequency varies markedly among species [19]. This broader CTD plasticity provides an evolutionary context for the high- versus low-GW/WG contrast within Poaceae, and is consistent with reduced constraint on the Ago-binding platform in the low-GW/WG paralog.

The available data do not establish the functional outcome of this divergence. Reduced motif abundance need not translate directly into reduced AGO binding, and low expression in surveyed tissues does not demonstrate transcriptional silencing throughout the plant life cycle. Similarly, conservation of the catalytic motif and ω values below 1 are compatible with continued constraint, but do not prove that the low-GW/WG copy is an active polymerase subunit. Retention of a restricted function, incipient degeneration and other forms of paralog specialization remain possible.

The broad distribution of both subtypes is consistent with an early Poaceae duplication. Attribution to the ρ whole-genome duplication requires additional evidence, such as wider-scale duplicated block relationships. *AGO5* and *AGO18* also underwent lineage-specific expansions in Poaceae and other Poales [61], but whether these expansions share a causal history with the *NRPE1* duplication remains unknown, because these AGO proteins participate in small RNA pathways that are not equivalent to canonical RdDM. Direct characterization of the two NRPE1 proteins, including their interacting partners, transcriptional activity and methylation phenotypes, will be needed to resolve their roles.

### Sampling limitations and a testable evolutionary framework

Three main limitations are particularly relevant to the proposed evolutionary framework. First, taxon sampling was strongly weighted towards angiosperms, with only four streptophyte algal and eight gymnosperm species. Apparent transitions may therefore shift with denser sampling of early-diverging lineages. Second, predicted proteomes and length or domain filters can miss truncated or highly divergent homologs. This is especially important for claims based on non-detection. Third, gene-tree placement can be affected by alignment uncertainty [67], long branches [68], rooting [69, 70] and differential paralog retention [71]. The acrogymnospermae SHH (Fig. 4) and SUVH (Additional Fig. S4) sequences outside named subfamilies illustrate why extant proteins should not be labeled as literal ancestors.

The contrasting SHH copy-number profiles in monocots and eudicots likewise provide a descriptive starting point rather than direct evidence of distinct targeting strategies. Ploidy, gene-model redundancy, genome duplication and phylogenetic non-independence must be addressed before linking copy-number differences to functional reliance on SHH1 or SHH2. Within these limits, our results support a testable model: older chromatin-associated proteins provided potential substrates for recruitment; differentiated polymerase lineages were established early in land plant evolution; seed plant diversification expanded targeting-related subfamilies; and subsequent angiosperm and lineage-specific duplications further differentiated the machinery. Testing protein interactions, histone recognition and methylation phenotypes across these transitions will reveal which phylogenetic changes correspond to mechanistic innovations. This framework shifts the question from when a complete pathway appeared to how related molecular modules acquired and diversified their contributions to RNA-guided chromatin silencing.

## Methods

### Taxon sampling and sequence resources

Proteome sequence files were downloaded from Phytozome (https://phytozome-next.jgi.doe.gov/), NCBI (https://www.ncbi.nlm.nih.gov/), Ensembl (https://www.ensembl.org/), Genome Warehouse (https://ngdc.cncb.ac.cn/gwh/documents), Figshare (https://figshare.com/), FernBase (https://fernbase.org/), Magnoliadb (http://www.magnoliadb.com:7777/), Bamboo genome database (https://www.genobank.org/bamboo), the Genome Database for Vaccinium (https://www.vaccinium.org/) and other public databases. The dataset comprised 217 green plant species and 11 non-plant outgroups. Species names, genome sources and associated information are provided in Additional Table S1. Taxonomic assignments followed the NCBI Taxonomy Database (https://www.ncbi.nlm.nih.gov/taxonomy).

### Identification of candidate homologs

OrthoFinder v2.5.5 [72] was used to infer orthogroups across the 228 proteomes using the following parameters: -S diamond -M msa -A mafft -os. Characterized proteins from *Arabidopsis thaliana* and other species, obtained from TAIR, Phytozome and UniProt (https://www.uniprot.org/), were used as queries to identify candidate orthogroups. Sequences from these candidate orthogroups were extracted and subsequently screened using family-specific criteria. Conserved domains were identified using hmmscan in HMMER v3.3.2 against Pfam release 35.0 [73], with an E-value threshold of 10^-□^. Candidate NRPB1, NRPD1 and NRPE1 proteins were required to be at least 900 amino acids in length and to contain the DFDGD motif [74], which corresponds to the catalytic metal A binding site residues conserved across the largest subunits of all RNA polymerases [75–77]. Candidate CLSY and DRD1/CHR34 proteins were required to be at least 600 amino acids in length and to contain both SNF2_N (Pfam: PF00176) and Helicase_C (Pfam: PF00271) domains [22]. SHH candidates were required to contain both a SAWADEE domain (Pfam: PF16719) and a homeodomain (Pfam: PF00046) [23, 24]. RDM1 candidates were screened for the RNA-directed DNA methylation 1 domain (Pfam: PF09187), whereas DMS3 candidates were selected using the DNA Methylation and Repair Associated family annotation PTHR33566 [33–35]. SUVH candidates were required to contain all three of the following domains: SET (Pfam: PF00856), SRA (Pfam: PF02182) and Pre-SET (Pfam: PF05033) [50]. KTF1 candidates were required to contain both the NGN (Pfam: PF02357) and KOW (Pfam: PF00467) domains [39]. DRM candidates were retrieved from orthogroups containing characterized DRM proteins. Subfamily assignments were based on phylogenetic placement relative to characterized reference proteins, together with diagnostic domain features where available.

### Sequence alignment and phylogenetic inference

Protein sequences were aligned using MAFFT v7.525 [78, 79] with --auto --anysymbol. Alignments were trimmed with trimAl v1.4.rev15 with -automated1 [80] or BMGE v1.1.2 [81] with -t AA -g 0.6 -h 0.5 -b 1 -w 3. Maximum-likelihood phylogenies were inferred using IQ-TREE v3.0.1 [82] with substitution models selected by ModelFinder (-m MFP) and branch support assessed using 1000 ultrafast bootstrap replicates.

### Microsynteny, expression and sequence divergence of Poaceae NRPE1

Local microsynteny around *NRPE1* loci was examined in 19 representative Poaceae species using the One Step MCScanX implementation in TBtools with default parameters [83]. The species set included the early-diverging Poaceae species *Pharus latifolius* and representatives of the BOP and PACMAD clades. Genomic neighborhoods of high- and low-GW/WG *NRPE1* were compared across these species, both within each subtype group and between the two groups.

Publicly available RNA-seq expression datasets for *Brachypodium distachyon* [84], *Hordeum vulgare* [85], *Oryza sativa* [86] and *Triticum aestivum* [87, 88] were obtained from Expression Atlas [89] and the Rice Genome Annotation Project [86]. Expression profiles of the two *NRPE1* subtypes were examined across the tissues represented in each dataset.

Protein-guided codon alignments were generated using pal2nal v14 [90]. Pairwise nonsynonymous (Ka) and synonymous (Ks) substitution rates were estimated separately within the high- and low-GW/WG groups using the LPB93 estimates reported by yn00 in PAML v4.10.10 [91, 92]. Sequence pairs with Ks < 0.01 were excluded. Distributions of pairwise Ka, Ks and ω = Ka/Ks values were compared between the high- and low-GW/WG groups using Wilcoxon rank-sum tests.

### Detection and structural comparison of SAWADEE-like regions

SAWADEE superfamily matches in CLSY proteins were identified using CD-Search against the Conserved Domain Database [93, 94]. The 49 detected fragments were aligned using MAFFT v7.525 [78, 79] with --auto, and a CLSY-specific profile hidden Markov model (HMM) was constructed using hmmbuild in HMMER v3.3.2. The resulting profile was used to search full-length early-diverging CLSY, CLSY1/2 and CLSY3/4 sequences using hmmsearch.

Representative CLSY and SHH SAWADEE domains from 14 species were aligned using MAFFT v7.525 [78, 79] with --auto to examine conservation at positions implicated in SHH1 histone recognition. AlphaFold-predicted structures of *A. thaliana* CLSY1 (AT3G42670) and CLSY2 (AT5G20420) were obtained from UniProt. Their N-terminal SAWADEE-like regions, corresponding to residues 11–121 in the analyzed models, were superimposed onto the SHH1–H3K9me2 crystal structure (PDB: 4IUT) using the align command in PyMOL v3.0.3. Structural similarity was summarized using Cα root-mean-square deviation (RMSD). The position of the histone peptide in the SHH1 complex was retained as a reference for visualizing potential steric incompatibilities in the superimposed CLSY models. Branch-site analyses were performed using codeml in PAML [91, 92] with model = 2 and NSsites = 2. The dataset comprised 39 representative sequences: 11 early-diverging CLSY sequences from bryophytes, lycophytes and ferns; six CLSY1/2 sequences from acrogymnospermae, ANA-grade, monocots and eudicots; and 22 SHH sequences from bryophytes, lycophytes, ferns, acrogymnospermae, ANA-grade, monocots and eudicots. The CLSY1/2 lineage was designated as the foreground, with the remaining sequences treated as background. An alternative model allowing the foreground positive-selection category to have ω > 1 was compared with a null model fixing that category at ω = 1. The likelihood-ratio statistic was evaluated against a χ² distribution with one degree of freedom, following the analysis implemented here. This test addresses episodic positive selection and was not treated as a direct test of relaxed purifying selection.

## Abbreviations

AGO: ARGONAUTE
CLSY: CLASSY
DCL3: DICER-LIKE PROTEIN 3
DDR: DRD1–DMS3–RDM1 complex
DRD1: DEFECTIVE IN RNA-DIRECTED DNA METHYLATION 1
DRM: DOMAINS REARRANGED METHYLTRANSFERASE
DMS3: DEFECTIVE IN MERISTEM SILENCING 3
dsRNA: double-stranded RNA
HMM: hidden Markov model
KTF1: KOW DOMAIN-CONTAINING TRANSCRIPTION FACTOR 1;
NRPB1/NRPD1/NRPE1: largest subunits of Pol II/Pol IV/Pol V
nt: nucleotide
Pol: RNA polymerase
RdDM: RNA-directed DNA methylation
RDM1: RNA-DIRECTED DNA METHYLATION 1
RDR2: RNA-DEPENDENT RNA POLYMERASE 2
RMSD: root-mean-square deviation
SHH: SAWADEE HOMEODOMAIN HOMOLOG
siRNA: small interfering RNA
SPT5L: SUPPRESSOR OF TY 5-LIKE
ssRNA: single-stranded RNA
SUVH: SU(VAR)3-9 HOMOLOG
TE: transposable element
ω: ratio of nonsynonymous to synonymous substitution rates.

## Declarations

### Ethics approval and consent to participate

Not applicable.

### Consent for publication

Not applicable.

### Availability of data and materials

The datasets analysed during the current study are available in public repositories. All accession numbers for the datasets are listed in Additional Table S1. All other data are included in this article and its additional files.

### Authors’ contributions

JL conceived the study. RG performed the analyses. ZZ provided conceptual advice. RG and JL wrote the manuscript. All authors read and approved the final manuscript.

## Acknowledgements

Not applicable.

## Additional Files

**Additional Fig. S1.** Alignment of SAWADEE domains from representative CLSY1/2 and SHH proteins. The four key SHH1 residues that recognize H3K9me2 and unmethylated H3K4 are highlighted in yellow.

**Additional Fig. S2.** Rooted maximum-likelihood phylogenetic tree of RDM1 proteins annotated in the analyzed genomes.

**Additional Fig. S3.** Rooted maximum-likelihood phylogenetic tree of DMS3 proteins annotated in the analyzed genomes.

**Additional Fig. S4.** Maximum-likelihood phylogeny of SUVH proteins annotated in the analyzed genomes. (a) Rooted maximum-likelihood phylogenetic tree of SUVH proteins. (b) Unrooted visualization of the major clades derived from the full phylogeny in (a). (c) Rooted maximum-likelihood phylogenetic tree of SUVH1/2/3/7/8/9 proteins.

**Additional Fig. S5.** Rooted maximum-likelihood phylogenetic tree of KTF1 proteins annotated in the analyzed genomes.

**Additional Table S1.** List of species and genome sources used in this study. (Provided as Additional Table S1.xlsx)

**Additional Table S2.** Summary of annotated protein families and phylogenetic analyses.

(Provided as Additional Table S2.xlsx)

**Additional Table S3.** GW/WG motif counts and expression data for the two NRPE1 subtypes in Poaceae. (Provided as Additional Table S3.xlsx)

**Additional Table S4.** Detection of SAWADEE domains in CLSY proteins by CD-Search and the CLSY-specific HMM. (Provided as Additional Table S4.xlsx)

**Additional Data S1.** Maximum-likelihood phylogenetic tree of NRPB1/NRPD1/NRPE1 proteins in Newick format.

**Additional Data S2.** Maximum-likelihood phylogenetic tree of CLSY and DRD1/CHR34 proteins in Newick format.

**Additional Data S3.** Maximum-likelihood phylogenetic tree of SHH proteins in Newick format.

**Additional Data S4.** Maximum-likelihood phylogenetic tree of RDM1 proteins in Newick format.

**Additional Data S5.** Maximum-likelihood phylogenetic tree of DMS3 proteins in Newick format.

**Additional Data S6.** Maximum-likelihood phylogenetic tree of SUVH proteins in Newick format.

**Additional Data S7.** Maximum-likelihood phylogenetic tree of the pruned SUVH2/9 and SUVH1/3/7/8 clade in Newick format.

**Additional Data S8.** Maximum-likelihood phylogenetic tree of KTF1 proteins in Newick format.

**Additional Data S9.** Maximum-likelihood phylogenetic tree of DRM proteins in Newick format.

