## supplemental figures for "Stepwise assembly and diversification of the RNA-directed DNA methylation machinery during green plant evolution"

**Additional Figures**

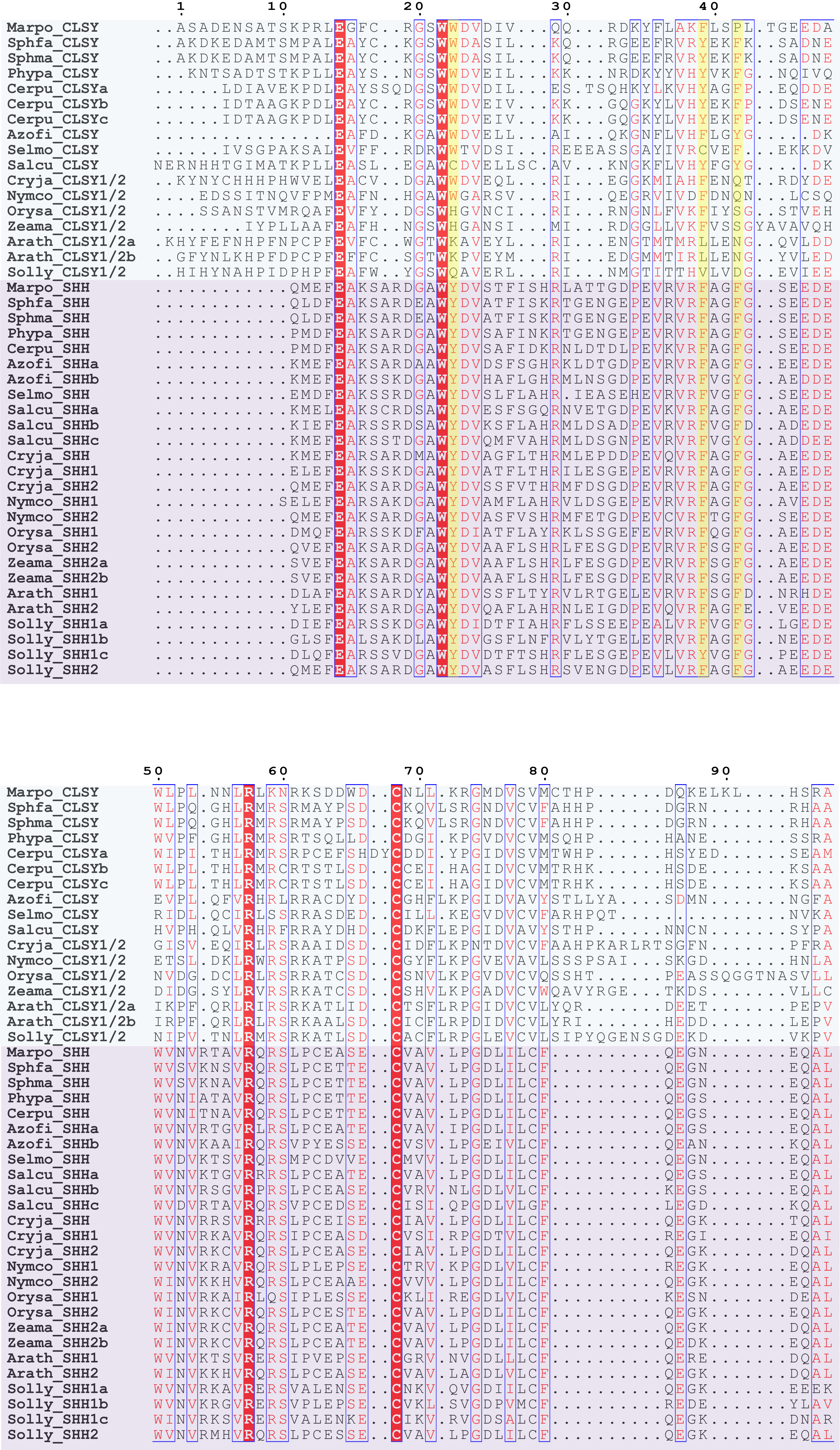

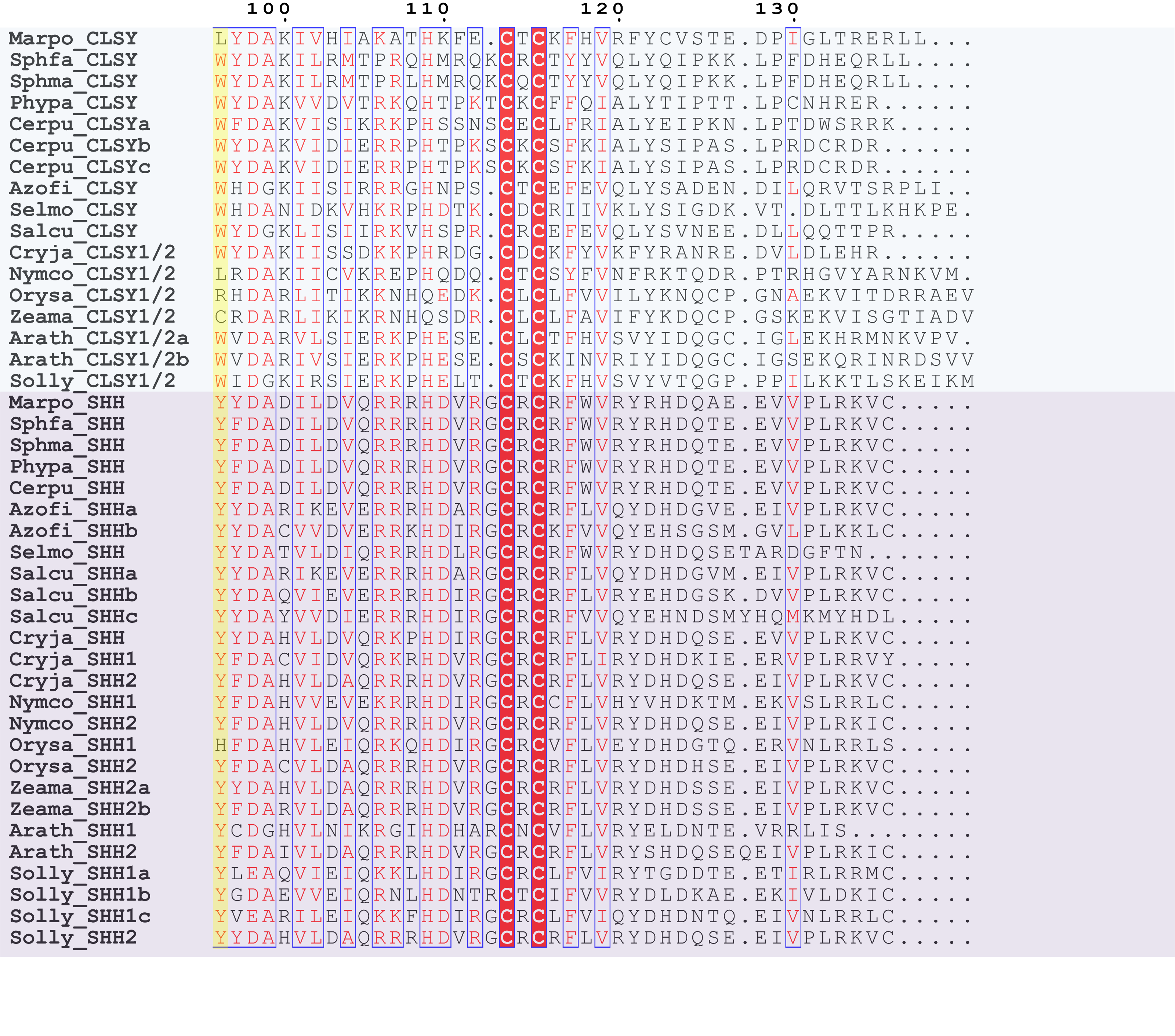

**Additional Fig. S1.** Alignment of SAWADEE domains from representative CLSY1/2 and SHH proteins. The four key SHH1 residues that recognize H3K9me2 and unmethylated H3K4 are highlighted in yellow.

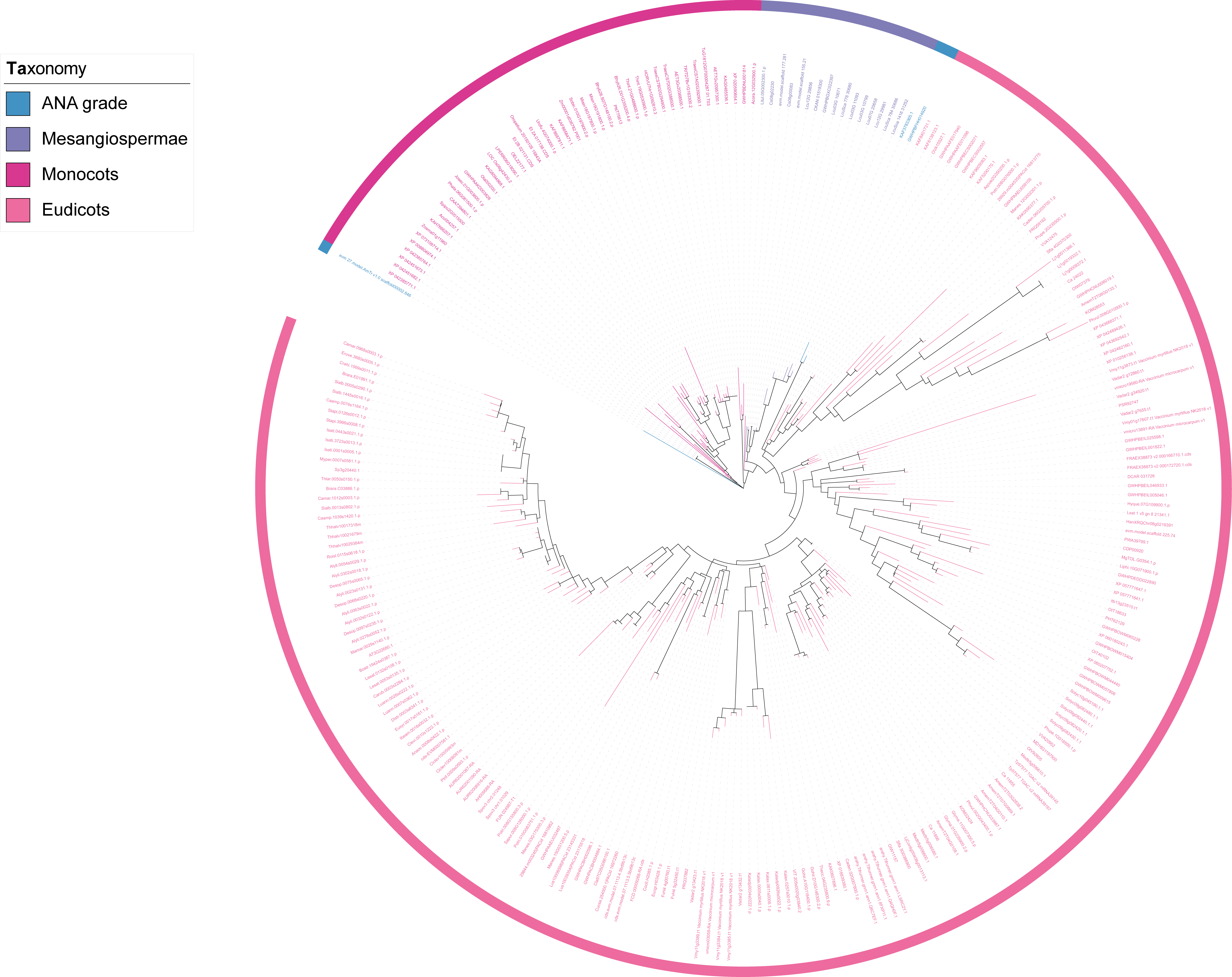

**Additional Fig. S2.** Rooted maximum-likelihood phylogenetic tree of RDM1 proteins annotated in the analyzed genomes.

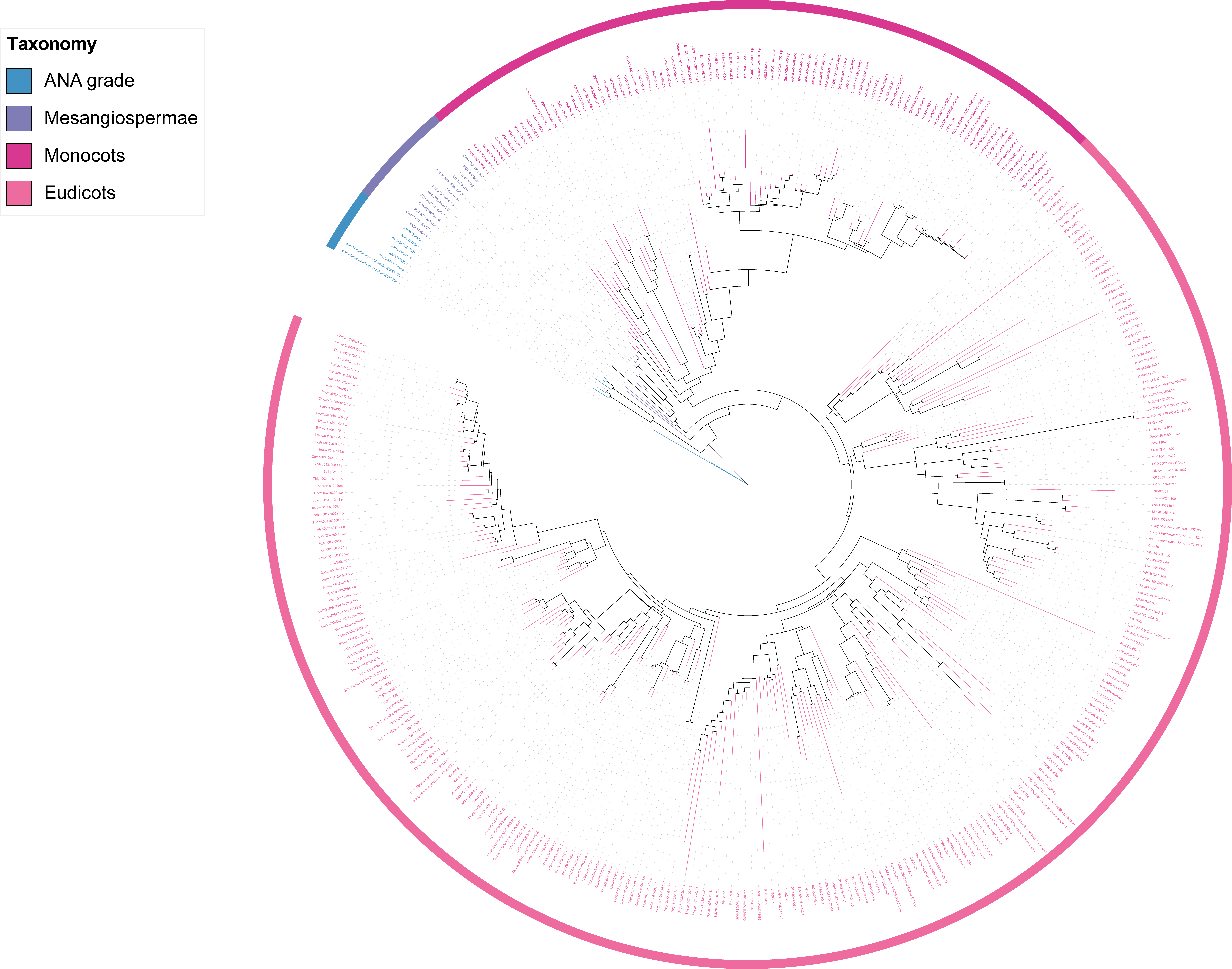

**Additional Fig. S3.** Rooted maximum-likelihood phylogenetic tree of DMS3 proteins annotated in the analyzed genomes.

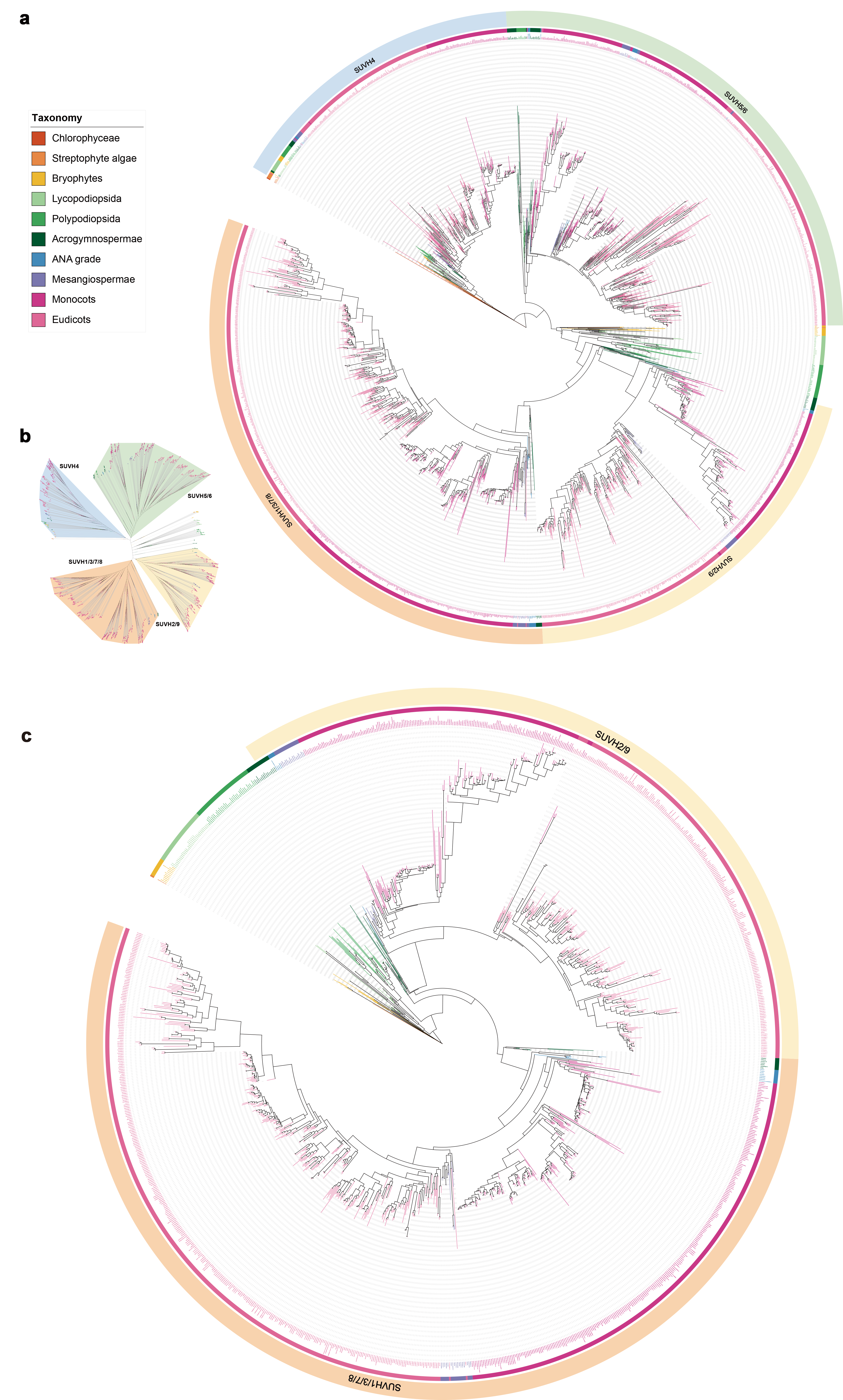

**Additional Fig. S4.** Maximum-likelihood phylogeny of SUVH proteins annotated in the analyzed genomes. (a) Rooted maximum-likelihood phylogenetic tree of SUVH proteins. (b) Unrooted visualization of the major clades derived from the full phylogeny in (a). (c) Rooted maximum-likelihood phylogenetic tree of SUVH1/2/3/7/8/9 proteins.

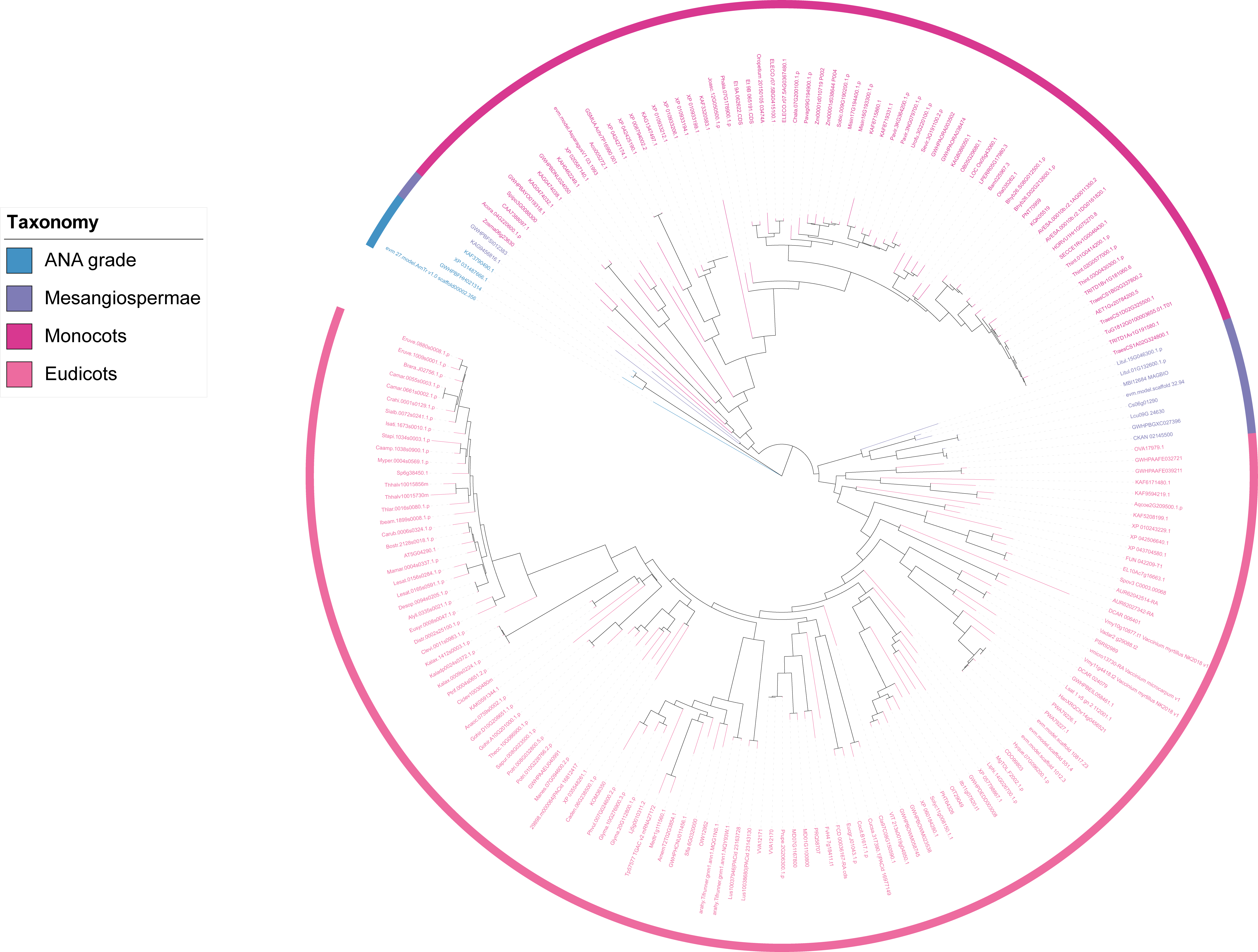

**Additional Fig. S5.** Rooted maximum-likelihood phylogenetic tree of KTF1 proteins annotated in the analyzed genomes.
